# Leveraging Canopy Position to Reveal Regulators of Photosynthesis in Energy Sorghum

**DOI:** 10.64898/2026.12.10.772986

**Authors:** Kithmee K. De Silva, Elena A. Pelech, Atinder Singh, Antony Maodzeka, Zhanguo Xin, Stephen P. Long, Tracy Lawson, Matthew D. Brooks, Laurie B. Leonelli

## Abstract

Energy sorghum (*Sorghum bicolor*) is a C₄ bioenergy crop whose productivity relies on photosynthesis throughout the canopy. Yet the regulatory networks coordinating photosynthesis across canopy positions remain largely unknown. In five accessions of field-grown energy sorghum, we sampled upper and lower canopy leaves from shaded and sunlit rows to separate the effects of light and leaf age on photosynthesis. Photosynthetic efficiency was jointly shaped by light and leaf age, whereas stomatal conductance was primarily driven by genotype. Likewise, gene expression was governed by both light and leaf age, with photosynthesis-related genes downregulated in shaded leaves. Integrating gene expression and physiology, we built a gene regulatory network and ranked transcription factors (TFs) by their predicted influence on photosynthetic traits. *In vitro* TF-binding assays (DAP-seq) supported network-predicted targets of *SbEREB109, SbbHLH102* and *SbMYB103* within trait subnetworks, and mutants of *SbARR29*, *SbWHIRLY2, SbC3H27* and *SbGLK14* were altered in traits they were predicted to regulate. Together, our work maps the regulatory network underlying light-limited photosynthesis across the sorghum canopy and illustrates how trait-focused network analysis can identify putative regulators of complex photosynthetic traits to target for improving productivity.

**Highlight:** We link gene expression with physiology to generate gene regulatory networks identifying and subsequently validating transcriptional regulators of important photosynthetic traits in a field-grown sorghum canopy.

## Introduction

As global demand for food, feed, fibre, and bioenergy continues to grow in a warming world, energy sorghum (*Sorghum bicolor*) has emerged as a promising bioenergy feedstock, combining the high biomass productivity of C₄ grasses with strong stress tolerance and relatively low water and nitrogen requirements (Mullet *et al*., 2014; Singh *et al*., 2025). Sustaining this productivity depends on maintaining photosynthetic carbon fixation throughout the canopy, not only in sunlit upper leaves (Zhu *et al*., 2010; Sales *et al*., 2021). In cereal crops, it is estimated that shade leaves contribute 45% of daily total canopy photosynthesis underscoring their importance to whole-canopy carbon gain (Long, 1993). However, photosynthetic efficiency in the shade, measured by the absolute maximum quantum yield of CO_2_ assimilation (ΦCO_2max,abs_), drops an average of 27% relative to sunlit leaves across multiple sorghum accessions (Jaikumar *et al*., 2021), suggesting sizeable losses in yield due to inefficiencies in photosynthesis under shade conditions. To design strategies to recoup this lost yield potential, we must first understand how photosynthesis is regulated in energy sorghum.

Photosynthetic traits have a complex genetic basis. Genome-wide association studies have identified 143 genomic regions associated with gas-exchange and chlorophyll fluorescence traits (Ortiz *et al*., 2017), and 104 candidate genes for non-photochemical quenching (Vath *et al*., 2026). While these studies identify genetic associations with certain traits, they do not resolve the regulatory relationships that underlie variation in photosynthetic phenotypes across conditions. Gene regulatory network (GRN) inference offers a complementary systems-level approach to disentangle this complexity by predicting relationships between transcription factors (TFs) and their potential targets. This approach can predict candidate regulators involved in coordinating photosynthetic processes (Halpape *et al*., 2023, Preprint; De Silva *et al*., 2025). Integrating these predictions with physiological traits and experimental validation links these transcriptional networks to photosynthetic performance.

Network-based studies have begun to identify regulatory components associated with photosynthesis in sorghum. For example, under drought and nutrient stress, the SbCDF2/3L and SbPYE/SbBTS homologues, respectively, emerged as transcription factors (TFs) regulating photosynthesis and chloroplast function (Mishra *et al*., 2025; Yu *et al*., 2026). Comparative GRNs inferred from public transcriptomes, including sorghum, have also identified candidate photosynthetic regulators conserved across seed plants occupying central roles in these networks (Wulf and Bräutigam, 2024). Complementing these approaches, single-nucleus transcriptomic and chromatin-accessibility atlases have resolved light-responsive, cell-type-specific photosynthetic programs during seedling de-etiolation in the context of C₄ evolution (Swift *et al*., 2024). While these studies provide a foundation for investigating photosynthetic regulation, they do not address how regulatory networks relate to measured photosynthetic traits across the contrasting light environments and leaf developmental stages of mature field-grown leaves

In order to dissect the regulatory architecture underlying photosynthesis in mature leaves across varied light and leaf position in sorghum, we combine physiology measurements of light-limited photosynthesis with gene expression profiling in leaves sampled across canopy positions in five field-grown sorghum accessions. We characterize how light and leaf age shape gene expression and a number of traits that contribute to photosynthetic performance and infer a GRN to identify candidate regulators of these traits. We parse our GRN into nine subnetworks describing regulatory relationships for: maximum quantum yield of CO₂ assimilation (ΦCO_2max,abs_); quantum yield of CO₂ fixation at incident light (ΦCO_2_); electron transport efficiency (ΦJ); Photosystem II (PSII) operating efficiency (Φ_PSII_); assimilation efficiency per PSII operating efficiency (*A*/ΦPSII); coupling efficiency of photochemistry to CO₂ fixation (ΦPSII/ΦCO₂); stomatal conductance (*g_sw_*); quantum yield of stomatal conductance to decreasing light (ΦG); and intrinsic water-use efficiency (*W_i_*). Selected TF candidates predicted to regulate different traits were validated using DAP-seq and mutant lines. We found that light and leaf age together lowered photosynthetic efficiency, a pattern also reflected in the expression of photosynthetic genes.

## Methodology

### Field growth conditions

The field experiment was conducted at the Energy Farm, University of Illinois Urbana-Champaign (40°03’N, 88°12’, 215 m above sea level) during the 2023 growing season. Soils at the experimental site are Drummer silty clay loam (Typic Endoaquolls). The site previously maintained a 2-year rotation of maize and soybean monocultures, where no nitrogen fertilizer was added before or after soybean planting, which is in accordance with the standard practice of the region. Pre-planting soil properties were 3.4% organic matter, pH 6.2, 13 kg P ha^−1^, 50 kg K ha^−1^. Three erectophiles (Bassi Kaba [PI514345], Keninke [PI526108], and Nieniko Dagafara [PI525653]) and three planophiles (MRV 164 [PI568755], PRE 0159 [PI276820] and IS_11077 [PI329319]) characterised by Jaikumar et al. (2021) were planted on June 4 with a four-row precision seed drill planter at 230, 368 plants ha^-1^. Experimental plots were arranged in a randomized complete block design with 4 replicate blocks of each accession (Supplementary Fig. S1). Each plot consisted of 8 rows in the East-West orientation with a row length of 5 m and spacing of 0.76 m. Spacing between plots in the East-West direction was 1.5 m and 4 m in the North-South direction to implement sun exposure for the border rows. Due to poor germination of MRV 164, the cultivar was excluded from measurements. Weather data throughout the growing season was measured from three weather stations at the Energy Farm while historic weather data was obtained from the Illinois Climate Network (Supplementary Fig. S2).

### Field gas exchange measurements

Photosynthetic leaf traits were measured with open path gas exchange systems equipped with a leaf chamber fluorometer of 6 cm^2^ (LI-6800, LI-COR, Lincoln, NE, USA). For each cultivar, two sun leaves (youngest fully expanded leaf) and two shade leaves (oldest leaf with no signs of senescence) with a developed collar in both the inner and border rows were collected pre-dawn. The cut ends were placed in water and immediately recut under water and kept under low light until measurement in the laboratory. This procedure avoids transient decreases in water potential and maximum photosystem II efficiency which can occur after dawn and later photosynthetic responses. Measurements were conducted between 25-28 July 2023 at canopy closure where one block was measured per day. Leaves were left to acclimate under an LED lamp (1600-1800 µmol m⁻² s⁻¹ photosynthetic photon flux density [PPFD]) for approximately 20 minutes before being inserted into the leaf chamber. Light-limited response (*A*/Q) curves consisted of 6 points under non-saturating light (200, 150, 100, 70, 50, 0 µmol m⁻² s⁻¹). Chamber conditions were maintained at 60% humidity, leaf temperature of 25°C, and 420 ppm sample CO_2_ concentration. When steady state was reached (maximum of 2 min at each light level), gas exchange parameters were logged with light-adapted steady-state fluorescence (F’), minimal fluorescence (F_o_), and maximal fluorescence (F_m_’) to estimate the operating efficiency of photosystem II (ΦPSII) as (Fm’-F’)/Fm’ (Baker, 2008). After gas exchange measurements, three leaf absorbance (α) measurements per leaf were taken with a CI-710 SpectraVue leaf spectrometer (CID-Bioscience, Camas, WA, USA) to calculate absorbed light (Q_in_*α = Q_abs_).

### Field light measurements

Canopy light interception was measured weekly with SS1 SunScan Canopy Analysis System (Delta-T, Cambridge, UK). The 1 m long probe with 64 quantum sensors was placed at ground level at a diagonal orientation between rows to incorporate a spatial average. Six measurements of transmitted PPFD (*I_t_*) were taken along the inner plot rows while simultaneous measurements of incident PPFD (*I_o_*) were taken with the BF5 Sunshine Sensor. The fraction of intercepted light was calculated as 1 - *I_t_*/*I_o_*. The spectral composition of light in the inner rows and incident light was also taken after light interception measurements with a spectrometer (LI-180, LI-COR, Lincoln, NE, USA) for each plot.

### Statistical analysis of physiological traits

Photosynthetic traits were derived from gas exchange and chlorophyll fluorescence measurements, as ratios or as slopes of linear regressions using lm() in R (v4.5.2) (Table 1). The effects of genotype and canopy position on each photosynthetic trait were tested using a two-way ANOVA with block as a fixed effect (trait ∼ Block + Genotype x Canopy position; adjusted P-value < 0.05 considered as significant), followed by Tukey’s HSD to compare canopy positions (aov and TukeyHSD functions in R (v4.5.2)). Three comparisons were reported; inner bottom vs border bottom (light, L), border bottom vs border top (leaf developmental age, D) and inner bottom vs inner top (light x age, LxD).

**Table 1.** Definitions of physiological traits used in the study.

| **Symbol** | **Definition** | **Equation** |
|---|---|---|
| *A* | CO<sub>2</sub> assimilation rate | *Measured* |
| g<sub>sw</sub> | Stomatal conductance to water vapor | *Measured* |
| ΦCO<sub>2</sub> | Quantum yield of CO<sub>2</sub> fixation at incident light | *Measured* |
| Q<sub>abs</sub> | Absorbed light | Q<sub>in</sub> x α |
| Φ<sub>PSII</sub> | Photosystem II operating efficiency | (F<sub>m</sub>’ − F’) / F<sub>m</sub>’ |
| ETR | Linear electron transport rate | ΦPSII × PPFD × α × 0.5 |
| ΦCO<sub>2max,abs</sub> | Maximum quantum yield of CO<sub>2</sub> assimilation | Slope of linear regression of *A* vs. Q<sub>abs</sub> |
| ΦJ | Electron transport efficiency | Slope of linear regression of ETR vs. Q<sub>abs</sub> |
| ΦG | Quantum yield of stomatal conductance to decreasing PPFD | Slope of linear regression of *g<sub>sw</sub>* vs. Q<sub>abs</sub> |
| W<sub>i</sub> | Intrinsic water-use efficiency proxy | *A* ÷ *g*<sub>sw</sub> |
| *A*/ΦPSII | Assimilation efficiency per PSII operating efficiency | *A* ÷ ΦPSII |
| ΦPSII/ΦCO<sub>2</sub> | Coupling efficiency of photochemistry to CO<sub>2</sub> fixation | ΦPSII ÷ ΦCO<sub>2</sub> |

*α: leaf absorptance*
*PPFD: incident photosynthetic photon flux density*

### RNA extraction, library preparation and sequencing

Leaf tissue for RNA-seq was sampled at solar noon (between 12:00 and 13:30 h (CDT)) the day before the same leaves were used for physiology measurements. Three leaf punches of 8 mm were collected per plant and immediately flash-frozen in liquid nitrogen. Frozen leaf samples were powdered in 2 mL tubes with 8-12 beads of Matrix D (cat #116540434, MP biomedicals, Solon, OH, USA) with the FastPrep-24 (MP biomedicals) cryo-rotor using the program: *3 x 6.5 m s^-2^ x 60 sec*. Total RNA was extracted using Qiagen RNeasy Mini kit (cat # 74106, Qiagen, Germantown, MD, USA) according to the manufacturer’s protocols, including on-column DNA digestion (RNAase-Free DNase set; cat # 79256, Qiagen). RNA samples were sequenced at the Department of Energy (DOE) Joint Genome Institute (JGI) using Illumina technology.

### RNA-seq preprocessing

Raw reads were filtered and trimmed using the JGI quality control pipeline. Adapters and artifacts were removed using BBDuk (kmer=25, 1 mismatch), with quality trimming at Q6 and removal of spike-in, PhiX, and ambiguous reads. Reads shorter than 25 bp or one-third of the original length were discarded. Cleaned reads were aligned to *Sorghum bicolor* v5.1 reference genome (Sbicolor_730_v5.0) using HISAT2 v2.2.1. Gene-level counts were generated with featureCounts using strand-specific parameters; only uniquely mapped reverse-strand reads were retained. Library strandedness was estimated by comparing forward and reverse strand assignments.

### Differential gene expression and trait correlation analysis

Differentially expressed genes were identified using DESeq2 (v1.40) using the design *Gene expression ∼ Canopy position + Genotype + Block*. Three contrasts between canopy positions were extracted: inner bottom vs border bottom (L), border bottom vs border top (D) and inner bottom vs inner top (LxD). Genes with *P_adjusted_* < 0.05 were considered differentially expressed. Genes correlated with each trait were obtained through Pearson correlation using the corr.test() function in psych (v2.5.6), retaining genes with *P_adjusted_ < 0.001*. Gene Ontology enrichment analysis was conducted using topGO (v2.26.0) with all expressed genes as the background (Fisher’s exact test with “elim” algorithm). P-values were adjusted with the Benjamini-Hochberg method, and terms with *P_adjusted_ < 0.05* were considered significantly enriched.

### Gene regulatory network construction

Expression profiles of DEGs were used to infer separate GRNs using ARACNE (Margolin *et al*., 2006), CLR (Faith *et al*., 2007), GENIE3 (Huynh-Thu *et al*., 2010) and GRNBoost2 (Moerman *et al*., 2019). The top 20% of predicted TF-gene interactions ranked by score were merged, and only edges supported by at least one mutual information-based approach (ARANCE or CLR) and at least one regression-based approach (GENIE3 or GRNBoost2) were retained to define a consensus network. Additionally, TF-TF edges inferred by both the regression-based methods were retained to ensure multi-level regulatory relationships within the GRN. This network was further filtered for genes with accessible chromatin in the promoter region using ATAC-seq data (Lu *et al*., 2019), yielding a high-confidence GRN.

### Building subnetworks and candidate regulator selection

Trait-specific subnetworks were constructed by selecting genes significantly correlated with each trait (*P_adjusted_*< 0.001). Within each trait-specific subnetwork, TF importance was quantified using five metrics: outdegree, betweenness centrality, and eigenvector centrality, Bayesian-average trait correlation and target gene enrichment. Outdegree, betweenness and eigenvector were calculated with the degree(mode = “out”), betweenness and eigen_centrality functions in the igraph package (v2.2.1). Bayesian average score was calculated per subnetwork by first calculating the mean absolute Pearson correlation coefficient (*r_mean_*) between a TF’s target genes and the trait. The value was shrunk towards the minimum absolute *r* across all genes (*r_min_*) using the equation: *Bayesian Average = ((r_mean_ * X) + (r_min_ * W))/(X+W)*, where *X* is the number of target genes and *W* is a prior weight (set to 10). This penalized TFs with few targets, whose mean correlations are less reliable. Target gene enrichment within each subnetwork relative to the full network was assessed by a hypergeometric test (phyper) and corrected with Benjamini & Hochberg (p.adjust). Each metric was independently ranked across TFs per trait, and TFs were retained only if they appeared in the top 10 of at least one metric and had target enrichment of *P_adjusted_ ≤ 0.05*. A weighted voting scheme was then applied: each metric cast a vote of 1 if the TF ranked in the top 10, with Bayesian average assigned a weight of 3, while outdegree, betweenness centrality, and eigenvector centrality were each assigned a weight of 1. Since the three centrality measures are strongly correlated and collectively reflect hub status, their combined weight (3) was set equal to that of Bayesian average to prevent network topology from dominating the score. The trait score for each TF was computed as the sum of weighted votes divided by the total possible weight (6), yielding a value between 0 and 1. The average TF importance score was the mean of trait scores across all nine traits, with traits lacking ranked measures assigned a score of zero. Orthologs of candidate TFs were screened using paperblast (Price and Arkin, 2017).

### DAP experiment and processing

Genomic DNA (gDNA) was extracted from aerial tissue (leaves and stem) of 14-day-old *Sorghum bicolor* (BTx623) seedlings. Approximately 5 µg gDNA was sheared to average ∼200 bp fragments using a Covaris M220 ultrasonicator. The DNA fragments were end-repaired (Fast DNA End Repair kit, Thermo Fisher Scientific, Waltham, MA, USA), A-tailed (Klenow fragment, New England Biolabs, Ipswich, MA, USA), and ligated to annealed Y-adapters (T4 DNA ligase, Promega, Madison, WI, USA). DNA was purified in between steps (Qiagen MinElute Reaction Cleanup kit, QIAGEN, Germantown, MD, USA), quantified (Qubit HS assay, Thermo Fisher Scientific, Waltham, MA, USA), and assessed by PCR using adapter-ligating primers (primers listed in Supplementary Table S1). Two independent DAP-seq experiments were performed for each TF using the same pooled gDNA libraries. TFs were cloned into pIX-HALO vector (ABRC stock number: CD3-1742) using LR gateway reaction (Thermo Fisher Scientific, Waltham, MA, USA) and expressed using the T7 TnT® Coupled Reticulocyte Lysate (Promega, Madison, WI, USA). HALO-TF proteins were immobilized using Magne® HaloTag® beads (Promega, Madison, WI, USA), washed, and incubated with 300ng adapter-ligated DNA. The TF-bound DNA was released from the beads at 98°C/10 min, followed by immediately cooling on ice before using them in a PCR enrichment step. Amplified PCR products (∼200-500 bp size) were gel-purified (Zymo gel extraction kit, Zymo Research, Irvine, CA, USA), pooled, quantified by qPCR, and sequenced on a NovaSeq X Plus 10B lane to generate 150 bp paired-end reads.

### DAP-seq preprocessing and analysis

Reads were adapter- and quality-trimmed with BBDUK (BBMap v38.36), retaining reads ≥50 bp with a minimum quality score of 20, and aligned to the *Sorghum bicolor* genome (S.bicolor v3.1.1, Phytozome 14) with BWA v0.7.17. Alignment files were processed with SAMtools v1.12 and PCR duplicate reads were removed using Picard v2.27.5. Peaks were called with MACS2 in narrow mode at FDR <0.05 using the two HALO-only control samples as a background. FRiP was calculated as the fraction of mapped reads present in peak regions using BEDTools (v2.28) and SAMtools. TFs for which fewer than 15% of peaks were shared between the two replicates were excluded. For the remaining TFs, peaks shared between replicates were considered as high-confidence peaks and used for downstream analysis. Top1000 peaks based on q-value were used for motif discovery with MEME-ChIP utilizing a second-order Markov background model. Peaks were annotated with ChIPseeker v1.38 using a TxDb object generated from the *Sorghum bicolor* v3.1.1 GFF3 annotation file. Only peaks identified in the promoter region (10 kb upstream to 2kb downstream of the transcription start site) were retained and further filtered for overlapping accessible chromatin regions (Lu *et al*., 2019) and genes expressed in the field experiment. TFs with more than 100 target genes after filtering were used to validate GRN-predicted targets.

### Mutant experiments and analysis

Sorghum lines carrying EMS-induced mutations in selected TFs were obtained from <u>SorbMutDB</u> (Sorghum bicolor Mutation Database) (Supp. Table S1). Seeds were sown in BM6 potting mix and grown in a growth chamber under a 12/12 hr day/night light regimen at 500 µmol m⁻² s⁻¹ with 65% relative humidity and 25 °C temperature. Mutant plants were confirmed by PCR amplification and sequencing (primers listed in Table S1), and confirmed homozygous plants were grown for six weeks before physiological measurements. Photosynthetic activity was measured using the same gas exchange protocol as described for physiological measurements above. Physiological traits of each mutant were compared with the BTx623 control. Light-response data were analyzed by fitting linear mixed models (line, PPFD and their interaction as fixed effect and plant as random effect) using lmer() function in lme4 (v2.0.6). Differences from BTx623, both averaged across light levels and at individual light levels were tested with Dunnett contrasts using emmeans (v2.0.1). For derived traits, two-sided Welch’s *t*-tests were done (treating each plant as an independent observation) using the t_test() function in rstatix (v0.7.3), and differences were considered significant when *P* < 0.05.

## Results

To explore gene regulatory networks of sorghum photosynthesis, we used five energy sorghum genotypes with contrasting canopy architecture to provide a range of light penetration into the inner canopy. Bassi Kaba, Keninke, and Nieniko Dagafara represented erectophiles with more vertically oriented leaves, while IS_11077 and PRE_0159 represented planophiles with more horizontally inclined leaves, as classified by leaf inclination angle in a previous screen (Jaikumar *et al*., 2021). Sorghum genotypes were grown in a randomized block design in the field during the 2023 growing season (Supp. Fig. S1). The average daily maximum air temperature was slightly higher than the 30-year mean across the growing season, however, cumulative precipitation was higher than the 30-year mean due to greater rainfall before planting (Supplementary Fig. S2). Plants were sampled 41 days after emergence, after canopy closure. At this stage, light quantity (PPFD) within canopies was reduced to almost 98% relative to incident light, and the average red:far-red ratio (light quality) fell from 1.37 to 0.14, respectively (Fig. 1A).

**Figure 1.**
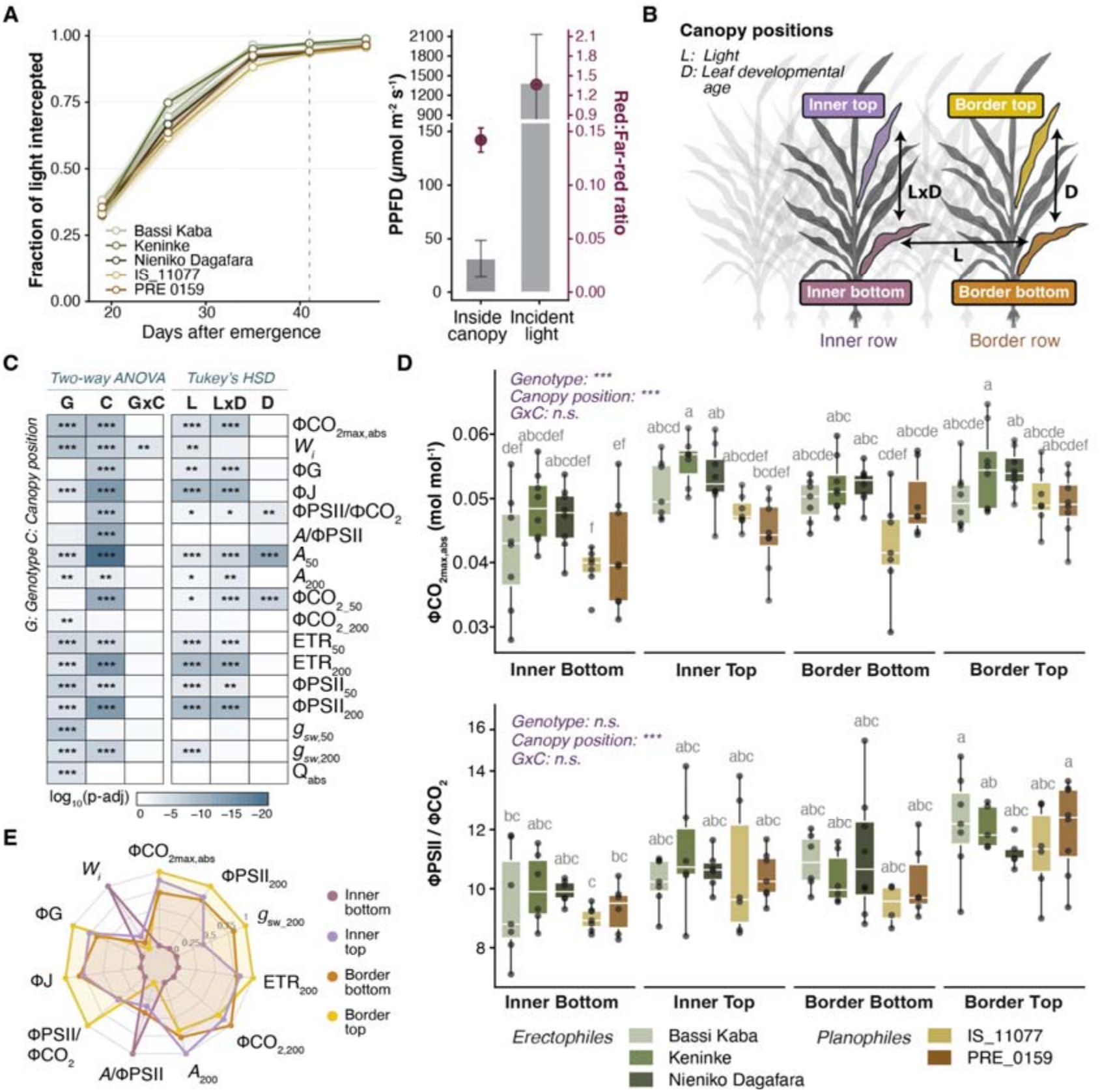
The effects of canopy position on physiology across energy sorghum genotypes. (A) Fraction of intercepted light during canopy development (dashed line marks the sampling date), along with the photosynthetic photon flux density (PPFD) and red:far-red light ratio inside the canopy compared to incident light at sampling. (B) Sampling design used to distinguish the effects of light (L: inner-bottom vs border-bottom), leaf age (D: border-bottom vs border-top), and combined (L×D: inner-bottom vs inner-top) effects. (C) Heatmap of statistical significance for photosynthetic traits. Effects of genotype (G) and canopy position (C) were tested by two-way ANOVA and the L, D, LxD comparisons by Tukey’s HSD. Color indicates -log_10_(P_adj_). (D) Maximum quantum yield of CO_2_ assimilation on an absorbed-light basis (ΦCO_2max,abs_) and coupling efficiency of PSII photochemistry to CO₂ fixation (ΦPSII/ΦCO_2_) at 200 PPFD for each canopy position within genotypes. (E) Radar/spider plot of selected traits across the canopy positions (trait values scaled to z-scores). Letters indicate significant differences between canopy positions across genotypes (Tukey’s HSD; n = 8 plants per group). Results of two-way ANOVA (Genotype × Canopy position) are shown in purple text. In all panels, significance levels: \**P_adj_* < 0.05, \*\**P_adj_* < 0.01, \*\*\**P_adj_* < 0.001. **Alt text:** Graphs and a schematic labelled A to E. A is a line graph of canopy light interception over the season and a graph comparing light intensity and red to far-red ratio inside the canopy with incident light. B is a schematic of the canopy positions sampled. C is a heatmap showing the statistical significance of genotype and canopy effects on photosynthetic traits. D is boxplots of two photosynthetic efficiency traits across genotypes and canopy positions. E is a radar plot of selected traits across canopy positions.

We sampled upper-canopy (youngest fully expanded) and lower-canopy (oldest non-senesced) leaves from shaded inner rows and sunlit border rows, giving four canopy positions (C): inner top, inner bottom, border top and border bottom (Fig. 1B). Lower leaves of similar age were shaded in inner rows but sunlit in border rows, whereas upper leaves of similar age remained sunlit in both rows. This allowed us to isolate the effect of light environment (L) by comparing inner with border bottom leaves, leaf developmental age (D) by comparing border bottom with border top leaves, and the interaction between both factors (LxD) by comparing inner bottom with inner top leaves. For each leaf, we paired photosynthetic traits (Table 1) from the light-limited (*A*/Q) curves measured at non-saturating light (200 to 0 PPFD) with bulk RNA-seq profiling. This allowed us to study how the light environment and leaf age, together with genotype, shape physiology and gene expression in sorghum.

### Photosynthetic traits are predominantly shaped by genotype, light and canopy position

To determine the influence of leaf age (D), light (L) and the interaction (LxD) on photosynthetic performance across genotypes (G), we examined a suite of photosynthetic traits (Table 1; Supp. Table S2) in leaves from all four canopy positions (C) (Fig. 1B) and looked for significant correlations (Fig. 1C). Results of our statistical analysis for photosynthetic trait variation for individual genotypes are shown in Supplementary Fig. S3.

Most traits (ΦCO₂_,max_abs_, *W_i_*, ETR, ΦJ, ΦPSII, and *g_sw_* at 200 PFFD) were significantly affected by both genotype and canopy position independent of any interaction between these factors except for *W_i_* (Fig. 1C). Canopy position had the most significant effect on *A* and ΦCO₂ at lower light intensities (50 PPFD), whereas ETR and ΦPSII were most significantly affected by canopy position at higher light intensities (200 PPFD). Light (L) significantly impacted all traits except *A*/ΦPSII, ΦCO₂__200,_ and *g_sw_50_*, while leaf age (D) impacted ΦPSII/ΦCO₂, *A* and ΦCO₂ at 50 PFFD. The interaction of LxD significantly impacted all traits except *g_sw_* and ΦCO₂ at 200 PFFD (Fig. 1C).

The maximum quantum yield of CO₂ assimilation (ΦCO₂_,max_abs_) was significantly affected by both genotype (*P_adj_ = 1.21 x 10^-7^*) and canopy position (*P_adj_ = 3.82 x 10^-9^*), but their interaction had no significant effect on the trait (*P_adj_ = 0.44*; Fig. 1C). On average, shaded inner bottom leaves had the lowest ΦCO₂_,max_abs_ values while sunlit border top leaves had the highest values irrespective of canopy architecture (Fig 1D, upper panel). While light and its interaction with leaf age significantly impacted ΦCO₂_,max_abs_, leaf age (D) alone did not impact this trait. In contrast, ΦPSII/ΦCO₂ which is also a highly derived trait representing the coupling efficiency of PSII photochemistry to CO_2_ fixation, was not significantly impacted by genotype but rather by canopy position; with significant effects of L, LxD, and D (Fig. 1C; Fig 1D, lower panel). Figure 1E integrates how a selection of physiological traits varied across canopy positions and summarizes the degree of this variation.

### Light and leaf age interactions coordinate transcriptional programs, driving downregulation of photosynthesis-related genes in shaded canopy layers

To determine the genetic components underpinning physiology, we performed paired gene expression profiling from the same leaves we used for physiology measurements. Consistent with what we observed for physiological traits (Fig. 1C), transcriptomic profiles had strong genotype-driven differences (Fig. 2A). Within individual genotypes, condition-specific transcriptional shifts were also detectable, although the extent of separation varied among genotypes.

**Figure 2.**
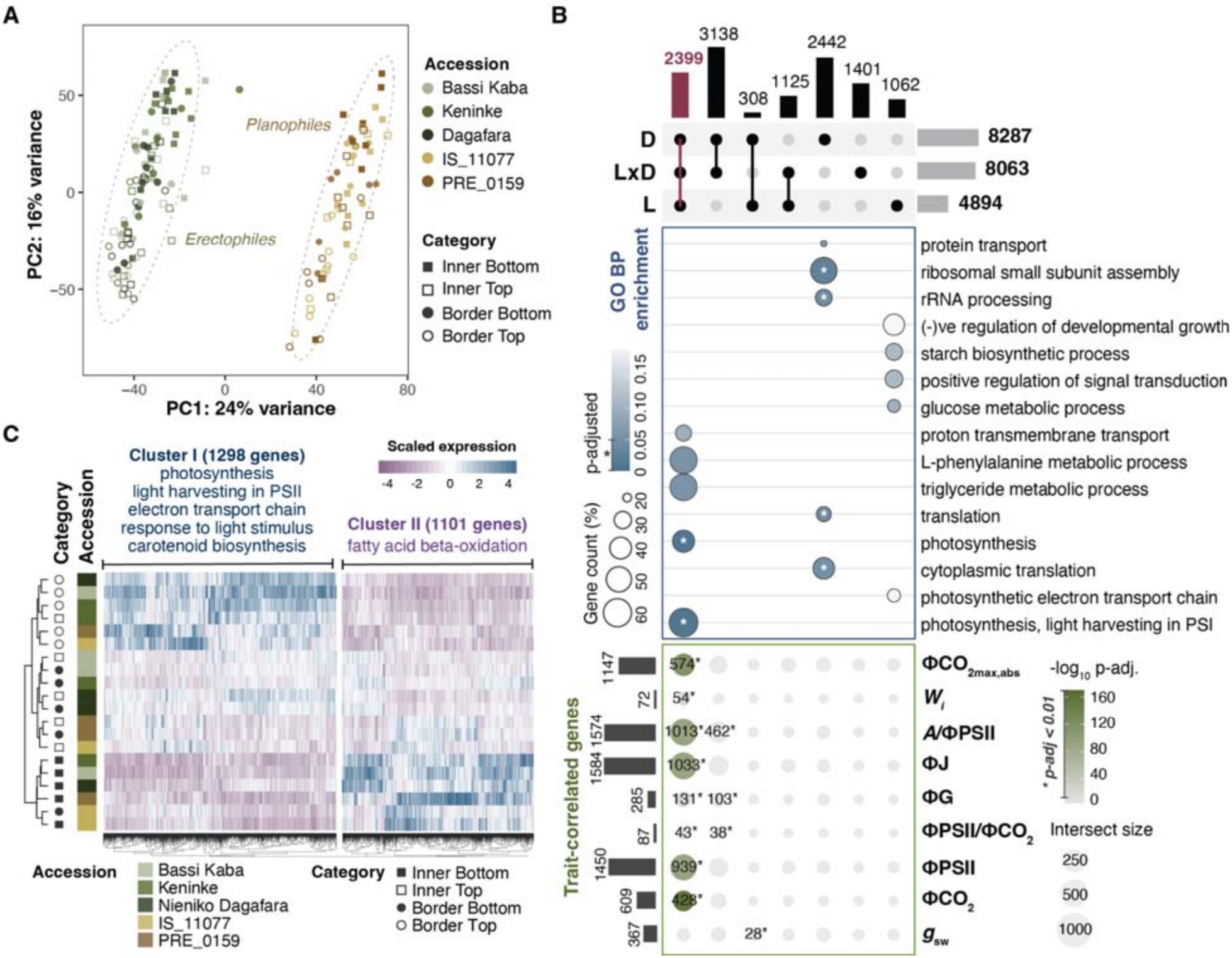
The effects of light and leaf age on gene expression across energy sorghum genotypes. (A) Principal component analysis of all samples showing genotype-driven clustering of expression profiles. (B) Overlap of differentially expressed genes among the L, D and LxD contrasts (top) with their associated GO enrichments (middle; \**P_adj_* < 0.05) and overlap with trait-correlated genes (bottom) for each intersection (gene filter: *P_adj_* < 0.001; overlap enrichment \**P_adj_* < 0.01). (C) Heatmap of the 2399 DEGs shared by the L, D and LxD contrasts with enriched GO biological process enrichment (*P_adj_* < 0.05). **Alt text:** Graphs labelled A to C. A is a principal component analysis scatter plot of all RNA-seq samples. B is an UpSet plot of differentially expressed genes among L, LxD and D contrasts with dot plots of enriched gene ontology terms and of overlap with trait-correlated genes for each intersection below. C is a heatmap of 2399 differentially expressed genes shared by all three contrasts, with enriched biological processes noted.

To capture transcriptional responses to leaf position and light, we pooled samples from all genotypes, leveraging the variation among genotypes to identify patterns shared across genotypes. Following a similar rationale to the trait analysis, we performed three pairwise differential gene expression contrasts as L, LxD and D (Fig. 1B). These comparisons identified 4,894, 8,063, and 8,287 differentially expressed genes (DEGs; a total of 11,875 DEGs), respectively (Fig. 2B; complete list of DEGs available in Supp. Table S3). Interestingly, only the 2,399 DEGs shared across all 3 contrasts were significantly enriched for photosynthesis-related biological processes, including light harvesting in PSI (Fig. 2B). The 2,442 DEGs unique to the leaf age (D) contrast were enriched for translation-related processes. Although not significant, the 1,062 DEGs unique to light included more genes involved in glucose metabolism (*P_adj_* = 0.1438) and starch biosynthesis (*P_adj_* = 0.1743) than expected.

Within the photosynthetic pathway, 156 of the 207 genes were differentially expressed. Most of these genes (131/156) responded to both light and leaf age. However, the dominant driver differed between light reactions and carbon fixation (Supplementary Fig. S4). Most light reactions-related genes responded predominantly to light (down-regulated mostly in shaded leaves). Carbon fixation genes, in both C_4_ and Calvin-Benson cycles, were driven more by leaf age (i.e. downregulated in lower canopy leaves of both sunlit and shaded rows compared to upper leaves). Our DEGs also included 68 out of 110 candidate genes for non-photochemical quenching identified in a sorghum diversity panel (Vath et al., 2026). Most responded to LxD interactive effects (44), with fewer for leaf age (17) or light (7) alone. Clustering of these genes revealed a strong effect of canopy architecture type and leaf age with a smaller effect of light (Supplementary Fig. S4).

Separately, we performed a Pearson correlation analysis between gene expression and measured physiological traits to determine whether the variation in photosynthetic traits was reflected at the transcriptional level. Across the nine selected traits, we identified 2,796 trait-associated genes (*P_adj_ < 0.001*), with the number of genes varying among traits (Fig. 2B lower panel). For example, ΦCO₂_,max_, *A*/ΦPSII, ΦJ, and ΦPSII were each associated with over 1,000 genes, whereas *W_i_* and ΦPSII/ΦCO₂ were associated with fewer than 100 genes. However, as these traits were derived from different components of the same light-response curves, we expected some degree of correlation among/between traits, and consequently, shared genes among their associated gene sets (Supplementary Fig. S5; Supp. Table S3). Of the 2,796 trait-associated genes, 1,354 (48.4%, *P* = 10^-348^) overlapped with the 2,399 DEGs influenced by the L, LxD, and D effects (and enriched for photosynthesis), with significant overlaps observed for all traits except for g_sw_ (Fig. 2B, lower panel, first column). These 2,399 DEGs also included genes associated with *A*/ΦPSII (1103 genes), ΦCO_2max,abs_ (574 genes), ΦJ (1033 genes) and ΦPSII (939 genes). The L, LxD, and D-influenced DEGs shared across traits formed two major expression clusters: Cluster I which generally showed upregulation of photosynthesis-related genes in illuminated leaves relative to shaded leaves, and Cluster II which contained genes related to fatty acid degradation that were more highly expressed in the shaded inner bottom leaves compared to sunlit leaves (Fig. 2C).

### An integrative sorghum gene regulatory network identifies transcription factors linked to photosynthetic traits

Transcriptional responses to environmental and developmental cues are often coordinated by TFs that tightly regulate cellular processes. To pinpoint such candidate regulators of photosynthesis, we constructed gene regulatory networks (GRNs) from the transcriptome of 12,519 genes, including 11,875 DEGs with 1,429 TFs as regulators (Fig. 3A). For this, we used an ensemble of four network inference approaches (Fig. 3A; see Methods for network construction details), which can give more accurate and robust networks than using a single method (Marbach *et al*., 2012). The resulting consensus GRN had no disproportionate contribution from any individual network inference approach and preserved the characteristic degree distribution and scale-free topology of the individual networks (Supplementary Fig. S6). We restricted target genes to those located in accessible chromatin regions identified by ATAC-seq data (Lu *et al*., 2019). The resulting high-confidence GRN comprised 430,179 TF-gene interactions, spanning 1,429 TFs and 9,086 genes (Fig. 3A; more details in Supplementary Fig. S6 and full GRN in Supp. Table S4).

**Figure 3.**
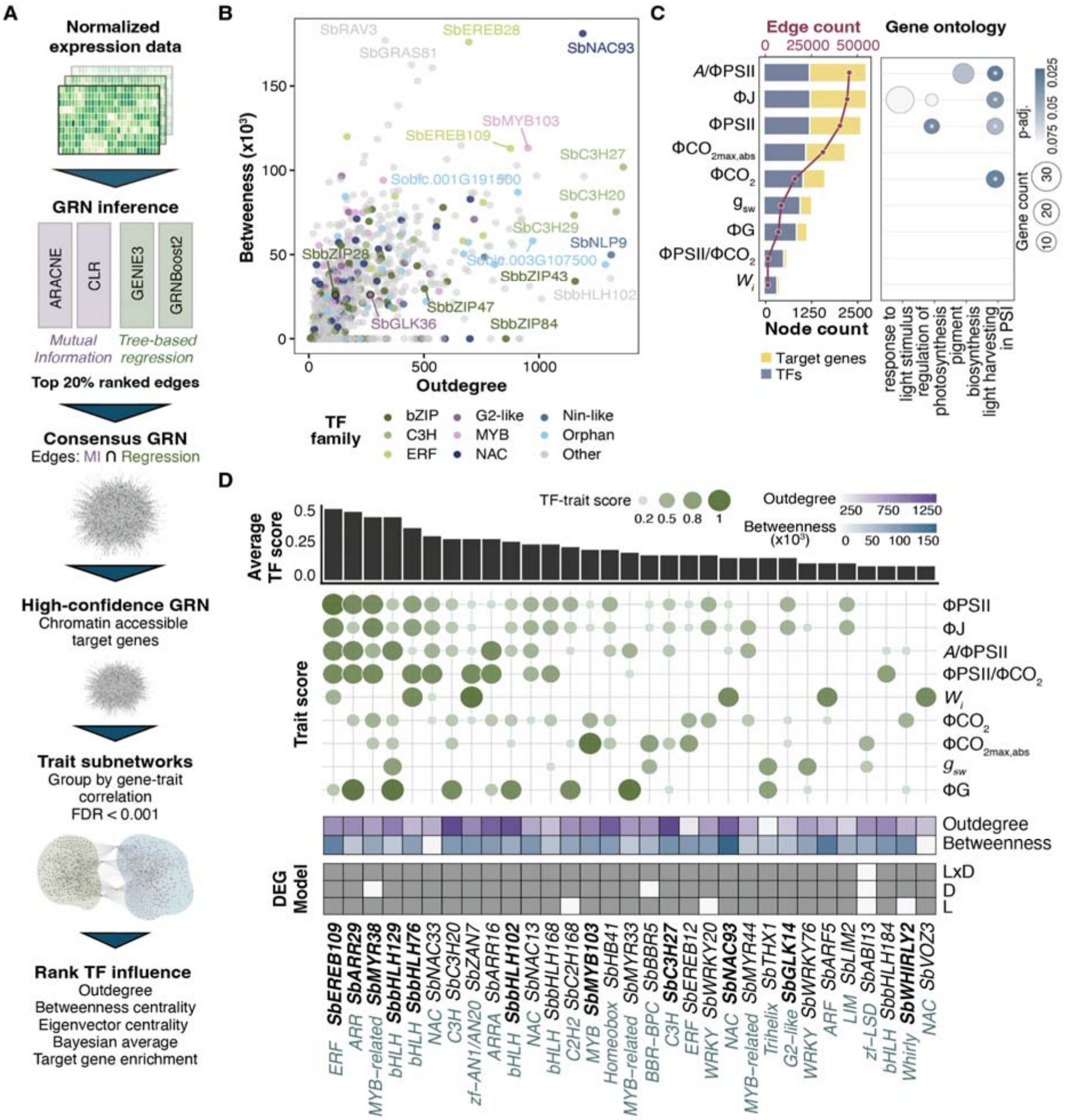
Integrating gene-trait associations into a gene regulatory network (GRN) to prioritize candidate regulators. (A) Workflow for GRN construction with network statistics after each filtering step. (B) TF connectivity in the final GRN, shown as outdegree against betweenness. TFs with high outdegree and/or betweenness are highlighted. Colors indicate selected TF families. (C) Trait subnetworks built on gene-trait correlations; network composition and Gene Ontology enrichment of subnetwork genes (\**P_adj_ < 0.05*). (D) The 30 top-ranked TFs regulate photosynthetic traits. Panels show the average TF score (top) and individual trait scores (middle), along with outdegree, betweenness centrality and DEG model for each TF (bottom). TFs selected for validation are highlighted in bold. **Alt text:** Graphs and a flowchart labelled A to D. A is a flowchart of gene regulatory network construction steps. B is a scatter plot of transcription factor outdegree against betweenness centrality. C shows trait subnetworks with a barplot of network composition and a dotplot for enriched gene ontology terms. D is a heatmap of the 30 top-ranked transcription factors showing average and individual trait scores, with outdegree, betweenness and expression model for each gene.

Ranking the regulators in this GRN based on outdegree (number of predicted target genes) and betweenness centrality (frequency of occurring on shortest paths between other network nodes) identified TFs belonging to C3H (*SbC3H20/27/29*), NAC (*SbNAC93*) and AP2/ERF (*SbEREB28/109*) families as influential connectors ranking highly in both metrics (Fig. 3B; TF details given in Supp. Table S5). Conversely, TFs with modest outdegree but high betweenness, such as *SbRAV3* and *SbGRAS81,* bridge otherwise distinct parts of the network rather than acting as hubs. Known photosynthetic regulators such as *GLK1* (*SbGLK36*) and *HY5* (*SbbZIP28/47/84*) appeared to have more specialized roles within the GRN, with relatively low outdegree and betweenness.

### Trait-focused subnetworks narrow down candidate regulators of photosynthetic traits

To find regulators linked to our photosynthetic traits, we overlaid gene-trait associations (based on Pearson correlation) onto the GRN, creating trait-specific subnetworks. Trait subnetworks each retained only 1–14% of GRN edges, with subnetwork sizes ranging from ∼2,800 edges (*W_i_*: 60 genes and 558 TFs) to ∼60,000 edges (*A*/ΦPSII: 1,349 genes and 1,344 TFs; Fig. 3C). Surprisingly, although smaller subnetworks (*W_i_*, ΦPSII/ΦCO_2_, g_sw_ and ΦG) contained relatively fewer target genes (<300 genes), those genes remained highly connected within subnetworks, collectively regulated by more than 500 TFs (Fig. 3C). Consistent with our earlier findings (Fig. 2B), the subnetworks were enriched for biological processes including photosystem I light harvesting, regulation of photosynthesis and pigment biosynthesis (Fig. 3C).

To prioritize regulators within subnetworks we integrated network topology-derived metrics—outdegree, betweenness centrality, Bayesian average, eigenvector and target gene enrichment—into a trait-specific TF score. Additionally, TF scores averaged across traits identified broadly acting regulators (top 30 highest scored TFs shown in Fig. 3D; full list in Supp. Table S6). Highly ranked TFs frequently shared target genes and were associated with multiple traits, but TF connectivity alone was not predictive of average TF score, as the highest-outdegree or -betweenness TFs were not necessarily the top-ranked regulators. Top ranked TFs came both from large families (> 65 members), such as bHLH, C2H2, ERF, MYB and NAC, and from small families, such as WHIRLY (∼2 members) and ARR (∼18 members). From these, we prioritized candidates for further investigation, selecting broadly acting TFs predicted to regulate multiple traits (e.g. *SbEREB109 (Sobic.006G240500) and SbARR29 (Sobic.004G178000)*) and more trait-specific regulators such as *SbWHIRLY2* (*Sobic.010G035200*) and *SbGATA6 (Sobic.003G157300)*.

### DAP-seq binding supports GRN-predicted regulation of photosynthesis-related genes by *SbEREB109*, *SbbHLH102* and *SbMYB103*

To test the predictive power of our GRN-informed TF-trait rankings, we performed DAP-seq (DNA affinity purification sequencing assay) to identify genes directly bound by selected TFs. DAP-seq identified a total of 169,032 peaks for six TFs corresponding to 243-2,981 target genes per TF (average of 1,524 genes per TF), with ∼78% of binding sites located in the promoter region (10 kb upstream to 2 kb downstream of transcription start site; Figs. S7 and Supp. Table S7). However, the proportion of GRN-predicted targets supported by DAP-seq varied with an average of 13.3% across the TFs; for example, DAP-seq supported 31% of the GRN-predicted targets of *SbNAC93* (*Sobic.007G071000*; 365/1153), showing a significant enrichment (hypergeometric test, *P_adj_* < 0.001), while only 2% of *SbGLK14* targets were supported (*Sobic.003G353700*; 11/497; *P_adj_* = 0.0059) (Figs. 4A and S7; list of overlapping genes in Supp. Table S8). Among the top-ranked TFs identified in Fig. 3D, *SbEREB109 (Sobic.006G240500*; rank 1), *SbbHLH102* (*Sobic.007G033800*; rank 10) and SbMYB103 (*Sobic.009G083800*; rank 14) showed DAP-seq binding to genes associated with cell wall organization, oxidative stress, cellulose biosynthesis, and transcription and auxin signaling pathway (Fig. 4B; other TFs included in Supplementary Fig. S7). Although the GRN-DAP-seq intersections for these three TFs were significant (*P_adj_* < 0.001), the overlap was low; 17% (142/848) for *SbEREB109*, 9% (117/1,271) for *SbbHLH102* and 8% (76/922) for *SbMYB103*. Predicted genes that were also bound *in vitro* included genes involved in response to absence of light and monosaccharide metabolism for *SbEREB109,* light responses, circadian rhythm, light harvesting, and carotenoid metabolism for *SbbHLH102*, and pigment metabolism and stomatal movement regulation for *SbMYB103* (Fig. 4B). Although few DAP-seq targets of SbGLK14 overlapped with its GRN-predicted targets, the remaining DAP-seq targets included genes related to photosynthesis (Fig. S8).

**Figure 4.**
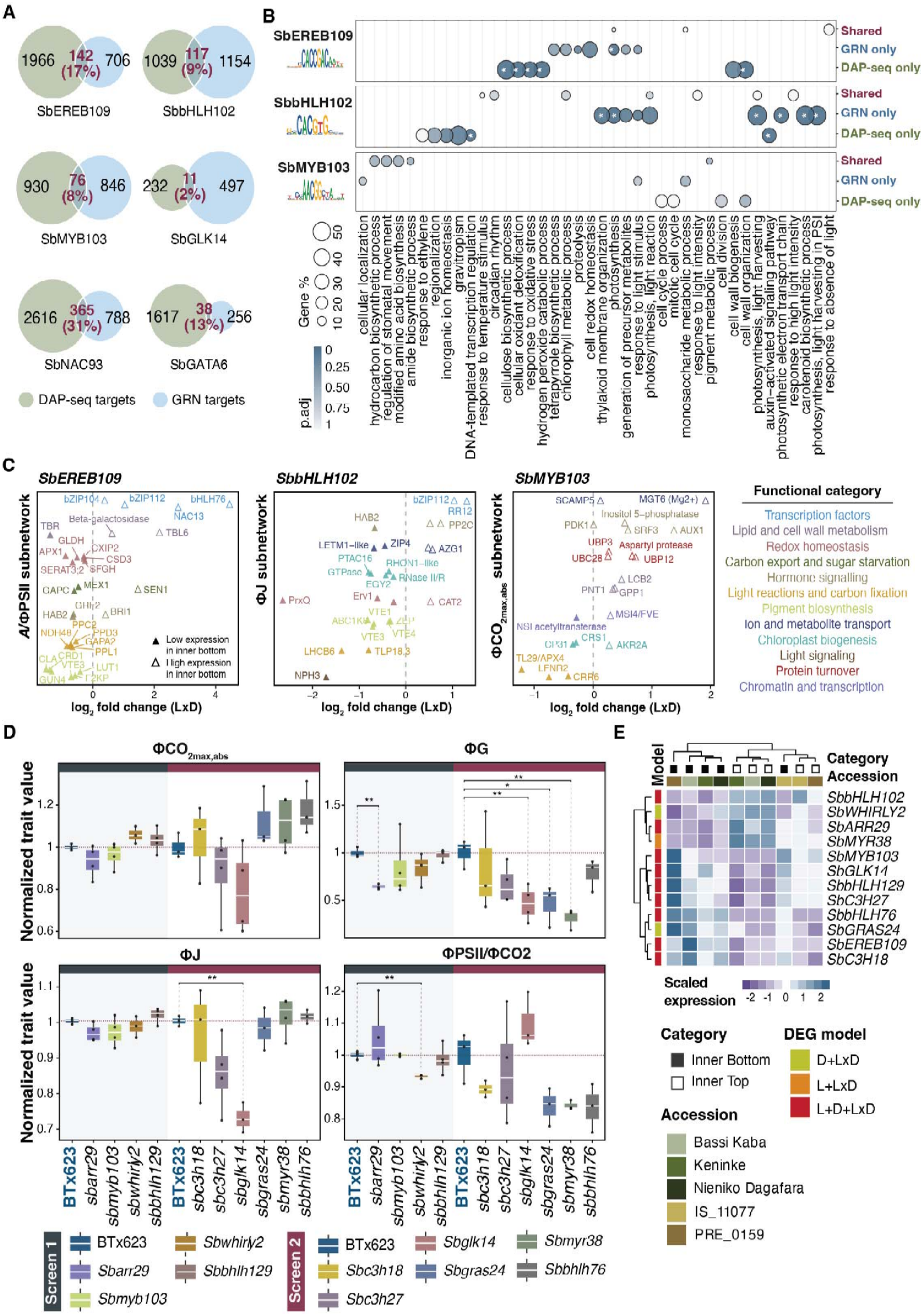
Validating candidate transcription factors using binding data and EMS mutants. (A) Overlap between DAP-seq targets and GRN-predicted targets for each TF. (B) Gene Ontology biological process enrichment of GRN-predicted, DAP-seq and shared targets for three candidate TFs; SbEREB109 and SbbHLH102 (\**P_adj_ < 0.05*). The top-ranked binding motif identified by MEME-ChIP is shown for each TF. (C) DAP-seq supported targets of SbEREB109 (left), *SbbHLH102* (middle) and *SbMYB103* (right) in the *A*/ΦPSII, ΦG and ΦCO_2max,abs_ subnetworks, respectively. Scatter plots show each target gene’s expression change in the LxD contrast grouped by gene functions. (D) Photosynthetic traits of EMS mutant lines compared with the BTx623 background control BTx623; ΦCO_2max,abs_, quantum yield of stomatal conductance (ΦG), electron transport efficiency (ΦJ) and ratio of photosystem II operating efficiency to maximum quantum yield of CO_2_ assimilation (ΦPSII/ΦCO_2_). Asterisks indicate significant differences from BTx623 (*t-test*; \**P* < 0.05; \*\**P* < 0.01; *n* = 4 plants per line). (E) Field expression of the screened TFs in the inner (shaded) and border (sunlit) bottom canopy leaves (each sample is the average of 8 replicates). **Alt text:** Graphs labelled A to E. A shows the venn diagrams of the overlap between DAP-seq and network-predicted targets for each transcription factor. B is the dotplot of enriched biological processes among predicted, DAP-sew and shared targets for three transcription factors. C shows the scatter plots of expression changes of targets of SbERBE109, SbbHLH102 and SbMYB103 colored by gene function. D is the box plots comparing photosynthetic traits of mutant lines with the BTx623 control. E shows expression of screened transcription factors in the shaded and sunlit bottom leaves in the field.

For each of these three TFs, DAP-seq supported targets were enriched in the trait-specific subnetworks that were predicted to be regulated by each TF: *A*/ΦPSII for SbEREB109 (75 of 142 targets, *P_adj_* < 0.001), ΦJ for SbbHLH102 (48 of 117 targets, *P_adj_* < 0.001) and ΦCO_2max,abs_ for SbMYB103 (32 of 76 targets, *P_adj_* < 0.001; Fig. 4C). Most of the targets of SbEREB109, which was highly expressed in shaded lower leaves, had lower expression in the shade, and included genes involved in light reactions, pigment biosynthesis, carbon export and redox homeostasis (Fig. 4C, left). Other targets of SbEREB109, including four TFs (*SbbHLH76, SbZIP104, SbZIP112, SbNAC4)*, as well as genes for cell-wall remodeling (β-galactosidase and TBL6), carbon export (SEN1) and hormone signaling (BR1) were up-regulated in the shade. *SbbHLH102*, which had lower expression in the shade, showed the inverse association. SbbHLH102 target genes for light harvesting (*LHCB6*), chlorophyll and carotenoid metabolism and photoprotection (*ZEP, VTE1/3/4*) were down-regulated, while TFs *SbbZIP112* and *SbRR12* and hormone signaling and transport genes were up-regulated (Fig. 4C, middle; Supp. Table S8). Most supported targets of SbMYB103 were up-regulated in the shade and involved in metabolite and ion transport, hormone signaling, protein turnover and lipid metabolism, while few targets in electron transport and chloroplast biogenesis were down-regulated in the shade (Fig. 4C, right).

### *In planta* evaluation validates SbARR29, SbWHIRLY2, SbGLK14 and SbC3H27 as regulators of distinct photosynthetic traits

To further assess the predictive power of our GRN, we obtained sorghum mutant lines carrying ethyl methanesulfonate (EMS)-induced homozygous mutations in ten candidate TFs predicted to be important for various photosynthetic traits and measured light-response curves at the same low photon flux densities used in our field experiments (50-200 µmol m⁻² s⁻¹; Supp. Table S1). Mutants were screened in two batches under similar growing conditions, each with its own BTx623 background control. In seven of the ten mutants, at least one altered photosynthetic trait was observed (*P < 0.05*; Figs. 4D, S8 and Supp. Table S9). Altered traits in *Sbarr29, Sbwhirly2, Sbglk14* and *Sbc3h27* (*sobic.004g357200*) mutants matched GRN predictions (Fig. 3D). *Sbarr29* mutants showed significantly lower ΦG (Fig. 4D), the trait for which SbARR29 was ranked the highest, as well as higher *W_i_* (Supplementary Fig. S8). SbWHIRLY2 was predicted to regulate ΦCO_2_ and *A*/ΦPSII, while its mutant had lower ΦPSII/ΦCO_2_ (Fig. 4D) and lower light absorbance (Supplementary Fig. S8). *Sbglk14* showed lower ΦJ and ΦPSII, both highly ranked predicted traits for that TF, as well as lower ΦG and *A*/ΦPSII. *Sbc3h27* mutants had lower ΦPSII (Supp. Fig S8), consistent with its predicted regulation of this trait. Although *Sbgras24* (*sobic.003g352600*) and *Sbmyr38* (*sobic.003g231800*) mutants also showed lower ΦG, neither TF was predicted to regulate this trait. However, SbGRAS24 was predicted to regulate g_sw_ and ΦG describes the light response of g_sw_. Consistent with this, *Sbgras24* showed slightly lower g_sw_ at 200 µmol m⁻² s⁻¹ although the difference was not significant. Although *Sbmyb103* mutants showed lower *A* and ETR at 200 µmol m⁻² s⁻¹ (Supplementary Fig. S8), the decrease in ΦCO_2max,abs_ - the trait it was predicted to regulate - was not significant (*P = 0.298*; Fig. 4D). *Sbbhlh129* (*sobic.009g088100*), *Sbbhlh76* (*sobic.004g228400*) and *Sbc3h18* (*sobic.003g220700*) mutants did not show significant differences relative to the BTx623 background control in any measured trait.

Finally, when we revisited the field expression of the TFs validated through DAP-seq and mutant analysis, we note that our GRN captured regulators with contrasting expression profiles in the shade (Fig. 4E). *SbbHLH102*, *SbARR29*, *SbWHIRLY2* and *SbMYR38* had lower expression in the shade, whereas *SbMYB103, SbbHLH76*, *SbbHLH129, SbGRAS24* and *SbEREB109* had higher expression. Together, these patterns reveal a regulatory system that employs different strategies to coordinate photosynthesis across the canopy.

## Discussion

Understanding how canopy photosynthesis is regulated can generate useful targets for crop improvement. Our study shows that the differences in photosynthetic traits and the expression of photosynthetic genes in sorghum depend on light and leaf age together, rather than light alone. We identify transcriptional regulators of genes involved in photosynthetic traits that contribute collectively to photosynthetic performance. The predicted role of several of these candidate regulators was supported by DNA-binding and mutant phenotyping.

### Leaf age modulates trait responses to light (the LxD effect)

Shaded leaves have been estimated to make a substantial contribution to canopy carbon gain, yet genetic analyses of photosynthetic traits in sorghum have typically relied on measurements from uppermost or youngest fully expanded leaves (Ortiz *et al*., 2017; Sahay *et al*., 2024; Singh *et al*., 2025). These studies have identified loci associated with carbon assimilation, photoprotection, and water-use efficiency, but were not designed to characterize how photosynthetic traits vary within a canopy. Previous work reported a photosynthetic inefficiency in the shaded leaves of C_4_ bioenergy crops, including maize, miscanthus and sorghum (Pignon *et al*., 2017; Collison *et al*., 2020; Jaikumar *et al*., 2021). Variation in the severity of this phenotype between sorghum genotypes (Jaikumar *et al*., 2021) led us to ask what factors influence photosynthesis throughout the canopy. Comparison of bottom-canopy leaves in the border and inner rows of maize and miscanthus plots concluded that light, not leaf age, causes the photosynthetic loss in the shade (Collison *et al*., 2020). Here, our equivalent ‘L’ contrast (inner vs border bottom canopy) in sorghum also indicated light was a strong driver of photosynthetic traits, but we also found that a leaf age by light interaction (LxD) contributed significantly to how leaf traits responded to their environments (Fig. 1C).

### Light and leaf age regulate different aspects of photosynthesis

As with physiology, both light and leaf age shaped gene expression. The large and significant overlap between genes influenced by light, leaf age and their interaction (L + LxD + D) and trait-associated genes (Fig. 2B) suggests that canopy responses are largely regulated at the transcriptional level. Expression of photosynthesis-related genes was strongly affected by the canopy position, but light and leaf age had a greater impact on different aspects of photosynthesis. That is, genes associated with the light reactions were more responsive to light and the genes for carbon fixation were more responsive to leaf age. Shade predominantly lowered expression of light-harvesting genes while leaf age lowered carbon fixation genes in both C_4_ and Calvin-Benson cycles (Fig. S4). This difference in regulation of photosynthetic components could create a mismatch between energy supply and demand, especially in light-saturated conditions. Indeed, such a mismatch has been proposed to underlie the poor shade acclimation of C₄ compared with C₃ plants, because C₄ photosynthesis must coordinate across mesophyll and bundle sheath cell types (Sage and McKown, 2006; Pignon *et al*., 2017). However, under the light-limiting conditions we used to measure photosynthetic traits, our physiology showed no mismatch; photosynthetic capacity/efficiency declined in shaded leaves (Fig. 1E) where the expression of both light-harvesting and carbon-fixing genes were lowered relative to leaves previously under full sun (Fig. S4).

### Dynamic tuning of canopy photosynthesis draws on regulators distinct from those that coordinate initiation of the photosynthetic machinery

Known photosynthetic regulators were present in our network but did not rank among the top candidates for the traits we investigated. Most validated photosynthetic regulators control chloroplast biogenesis and seedling development (Bi *et al*., 2005; Waters *et al*., 2009; Halpape *et al*., 2023, Preprint; Frangedakis *et al*., 2024). The low ranking of these TFs within our network suggests that mature leaves adopt a different network to acclimate photosynthesis to the canopy environment. This fits the partitioned, rather than hierarchical organization of the photosynthetic regulatory network proposed by Halpape et al. (2023). Moreover, our network did predict targets of *SbGLK36* (sorghum ortholog of GLK1) that overlapped 24 of the 164 ChIP-seq targets of maize GLK1 (Tu *et al*., 2022). These shared targets were involved in electron transport and chlorophyll biosynthesis. Additionally, several TFs predicted to regulate light harvesting (*SbMYR33, SbC3H31, SbEREB62* and *SbARR9*) and carbon fixation (*SbC3H20*/*29*) ranked among our top regulators (Wulf and Bräutigam, 2024).

### Putative roles of regulators link photosynthesis to light capture, carbon status, architecture and circadian control

Among the validated TFs in our study, SbbHLH102 was supported by DAP-seq as a regulator of light harvesting, chlorophyll and carotenoid biosynthesis pathway genes, which, like *SbbHLH102* were down-regulated in shaded leaves (Fig. 4C). The *Arabidopsis* homolog of SbbHLH102, *ILR3/bHLH105,* protects photosystem II during iron deficiency by promoting grana destacking (Akmakjian *et al*., 2021). Other bHLH TFs also regulate chloroplast development under micronutrient stress in maize (Mishra *et al*., 2025). SbbHLH102 may therefore be involved in maintaining light-harvesting and photoprotective components. Our results indicate *SbWHIRLY2* may act on the same machinery. WHIRLY proteins, acting in both plastids and the nucleus, are required for chloroplast development in maize and barley (Prikryl *et al*., 2008; Krupinska *et al*., 2019). *Sbwhirly2* mutants had lower leaf absorbance and higher ΦCO_2_ (Supplementary Fig. S8), indicating how disruption of this regulator may affect the photosynthetic machinery.

*SbEREB109* links photosynthesis to carbon status. Its maize homolog, *ZmEREB156* (68% identity) promotes starch synthesis through combined sucrose and ABA signalling (Huang *et al*., 2016). *SbEREB109* was most highly expressed in shaded leaves, and its putatively repressed targets were related to photosynthesis, carbon export, hormone signaling and pigment biosynthesis (Fig. 4). Therefore, *SbEREB109* may lower photosynthetic gene expression when carbon status/source strength declines as leaves become shaded.

Two regulators predicted to regulate stomatal traits link stomatal behavior to canopy architecture. *SbARR29* corresponds to a candidate regulator of leaf angle in sorghum (Natukunda *et al*., 2022) and its rice homolog regulates tiller angle (Gui *et al*., 2023, Preprint). Similarly, the maize homolog of *SbGRAS24* (ZmLUA, 56% identity), has been identified as a candidate regulator of leaf angle through hormone metabolism (Duan *et al*., 2022). The mutants of both showed altered stomatal traits (*Sbarr29:* ΦG and *W_i_* and *Sbgras24*: ΦG). As leaf angle shapes canopy architecture and leaf light environment, the observation that *SbARR29* and *SbGRAS24* are linked to stomatal traits is consistent with alterations in stomatal characteristics (including stomatal density, patterning, size and kinetic responses) with variation in light intensity (Casson and Gray, 2008; Lawson *et al*., 2002; Lawson and Vialet-Chabrand, 2019) and microclimate (Pantin *et al*., 2013). Finally, *Sbglk14* mutants had lower ΦPSII and ETR, while its barley ortholog (HvLUX1: 54% identity) is linked to circadian rhythm and photoperiod (Campoli *et al*., 2013). Because photosynthesis is under the circadian control, *SbGLK14* may tune photosynthetic gene expression to the daily light cycle. Neither bHLH mutant, *Sbbhlh129* or *Sbbhlh76*, showed any physiological differences from the control. As the bHLH family is one of the largest TF families in plants with its members often acting redundantly, related bHLHs may have compensated for the loss of either gene.

### Limitations and future directions

Network predictions and DAP-seq agreed only partly across the genome. This is common in plants (Orduña *et al*., 2023) and reflects how differently the two methods work. Networks capture both direct and indirect regulation, whereas DAP-seq detects only direct binding *in vitro* and without chromatin context, meaning that binding does not always lead to regulation (Brooks *et al*., 2019). Regardless, DAP-seq results supported network predictions within trait-specific subnetworks (Fig. 4C). The physiology screens of EMS mutants also supported network predictions. Of the ten mutants screened, four mutants were altered in at least one of the traits predicted to be regulated by the TF that was disrupted. Therefore, GRN analysis may be most informative when focused on biologically meaningful subnetworks.

However, several limitations remain. First, the mutants were EMS lines in grain sorghum BTx623 background, which differs from energy sorghum in growth habit and canopy development. Therefore, it is possible that TF activity may differ between the two backgrounds. EMS lines also carry background mutations, so independent alleles or gene-edited lines are needed to confirm the role of each TF. Regardless, the fact that point mutations in several TFs altered predicted traits was encouraging. Second, these mutants were grown in growth chambers to reduce environmental variability, which prevented self-shading. So, their responses in shaded canopies and their effects on canopy architecture (e.g. leaf angle in *Sbarr29* and *Sbgras24*) remains to be tested. Third, all photosynthetic measurements were done at non-saturating light, so the trait variation at saturating or fluctuating light was not captured. Finally, we used bulk RNA-seq which averages across mesophyll and bundle sheath cells, between which light signaling is partitioned in C_4_ species. Cell-type-resolved profiling of shaded and sunlit leaves would test whether the regulators identified here act in a cell-type-specific manner.

Shaded leaves are not simply sunlit leaves receiving less light. Their photosynthesis is transcriptionally reprogrammed by an interplay of light, leaf developmental age and regulators that integrate hormonal and developmental cues. Optimizing the expression of these regulators in the field, together with canopy designs that increase light penetration to lower leaves, offers a route to more productive C₄ bioenergy crops.

## Supplementary data

The following supplementary data are available at JXB online.

Table S1. Primers and EMS mutants used in this study

Table S2. Physiological trait data from the field experiment

Table S3. List of differentially expressed genes

Table S4. Consensus GRN

Table S5. Regulators in the GRN

Table S6. List of top TFs identified by the GRN analysis based on trait importance

Table S7. DAP-seq metrics for the Sorghum GRN DAP-seq

Table S8. Target gene intersect between GRN and DAP-seq

Table S9. Photosynthetic traits of EMS mutant lines and the BTx623 background control, measured in growth-chamber screens

Fig. S1. Randomized complete block design of six sorghum accessions within four blocks.

Fig. S2. Weather conditions in the field during the growing season.

Fig. S3. Photosynthetic traits derived from light-response measurements.

Fig. S4. Heatmap of photosynthetic pathway gene expression

Fig. S5. Correlations among photosynthetic traits and overlap of their trait-correlated genes.

Fig. S6. Constructing a high-confidence gene regulatory network.

Fig. S7. Genomic distribution and functional enrichment of DAP-seq peaks.

Fig. S8. Photosynthetic physiology of EMS mutant lines against the background control BTx623.

## Acknowledgements

We thank Tim Mies, David Drag and Ben Thompson for their support at the Energy Farm, and Cole Vondersitt and Brighid Zelko for their assistance with field work. We also thank Heather Lash, Rose Metallo, and Monte Flacke for their assistance with greenhouse work, Yodai Kawasaki and Edna Huerta for mutant genotyping, and Jing Dong for general lab support. We gratefully acknowledge the U.S. Department of Energy Joint Genome Institute (JGI) for RNA-seq library preparation and sequencing, and the DNA Services Core Facility at the Roy J. Carver Biotechnology Center for DAP-sequencing.

## Author Contribution

LBL, SPL and MDB: conceptualization; LBL, SPL, MDB and TL: methodology; KDS, EP, AS, and AM: investigation; ZX: materials; KDS, EP, AS, TL, MDB, and LBL: writing - original draft; KDS, EP, AS, AM, TL, MDB, and LBL: writing - review & editing.

## Data Availability

The RNA-Seq data underlying this article are available through the DOE Joint Genome Institute (JGI) Data Portal (https://data.jgi.doe.gov/) under proposal Award DOI https://doi.org/10.46936/10.25585/60012309 and DAP-seq data are available in the Gene Expression Omnibus (GEO) Database under accession no: GSE358264. Expression profiles of genes in the upper- and lower-canopy from inner rows can be explored in an interactive web application adapted from Jeong *et al*. (2025): https://leonelli-lab.shinyapps.io/SorghEasy/. Codes used for analysis are available on GitHub at https://github.com/desilvakithmee/Sbicolor_GRNanalysis.

## Abbreviations

TF: Transcription factor
GRN: Gene regulatory network
DAP: DNA-affinity purification

